# Label-free 3D brightfield image analysis framework for longitudinal drug-response tracking in cancer models

**DOI:** 10.64898/2026.11.30.770403

**Authors:** Silpa Chandrabhasi Sindhu, Angelo Audish, Priyanka Rana, Xingnan Li, Helen Rizos, Sidong Liu

## Abstract

**Background:** Drug response in 3D cancer models is commonly assessed using endpoint assays that provide limited temporal information. Label-free brightfield (BF) imaging enables repeated non-destructive monitoring, but quantitative analysis of 3D BF Z-stacks is challenged by weak boundaries, imaging artefacts and merged structures.

**Methods:** Longitudinal 3D BF imaging was analysed across four cancer-model datasets treated with trametinib, cisplatin or dabrafenib/trametinib. A 3D image-analysis framework combining Cellpose-SAM instance proposals with BF-specific post-processing generated cell-count and foreground-based treatment-response measures. BF-derived readouts were validated against independent fluorescence and CellTiter-Glo 3D endpoints and compared with segmentation baselines.

**Results:** BF-derived treatment-response measures showed positive agreement with fluorescence endpoints (Pearson *r* = 0.753–0.990) and CellTiter-Glo 3D viability (*r* = 0.908–0.995) across four cancer models. Longitudinal foreground-fraction-derived measurements captured dose- and time-dependent treatment-associated changes throughout the imaging period, providing response information between conventional endpoint measurements. The BF-specific processing strategy maintained positive biological agreement across all evaluated datasets and endpoint modalities despite heterogeneous cellular morphologies.

**Conclusions:** Label-free 3D BF imaging provides a non-destructive approach for longitudinal assessment of treatment response in 3D cancer models. Agreement with independent fluorescence and biochemical endpoints supports the biological relevance of the image-derived measurements and provides basis for broader evaluation in preclinical drug-response and patient-derived cancer models.

## 1 Background

Three-dimensional (3D) cancer models, including spheroids, organoids and bioprinted constructs, are increasingly used in drug-response studies because they better reproduce tumour architecture, cell-cell interactions, extracellular-matrix effects and treatment-associated phenotypes than conventional two-dimensional cultures [8, 14, 23]. Their relevance is particularly evident in functional precision oncology, where drug sensitivity and resistance are dynamic phenotypes shaped by genetic evolution, pathway (re)activation, phenotypic plasticity, tumour heterogeneity and microenvironment adaptation [13, 21, 25]. Consequently, quantitative analysis of drug response should capture not only terminal viability but also how cellular burden and morphology evolve during treatment.

In practice, however, treatment response is commonly assessed using endpoint measurements such as CellTiter-Glo 3D (CTG 3D)(Promega Corporation) or fluorescence-based assays [12, 20]. These measurements provide biologically informative readouts but are generally restricted to selected assay timepoints and may require destructive processing or additional labelling [4]. This limits the ability to resolve temporal response patterns such as early growth arrest, delayed cell death, partial recovery or progressive resistance [9, 28]. Repeated fluorescence imaging can provide temporal and spatial information, but staining and illumination may increase experimental complexity and introduce phototoxicity in longitudinal live-cell studies [10].

Label-free brightfield (BF) microscopy provides an attractive alternative because the same culture can be imaged repeatedly without fluorescent labelling or destructive sample preparation. Previous studies have shown that BF imaging contains biologically relevant information for drug-response assessment. Machine-learning and image-analysis approaches have been used to detect drug-induced phenotypic changes, estimate drug sensitivity in patient-derived tumour models and monitor organoid response longitudinally [3, 6, 11, 26]. Nevertheless, quantitative analysis of 3D BF data remains difficult. BF Z-stacks frequently contain weak or variable object boundaries, halo and shadow artefacts, uneven background texture, debris, out-of-focus structures and depth-dependent contrast variation [19, 26]. These effects can become more pronounced during treatment as cell density, morphology, aggregation and damage change across dose and time.

An additional limitation is that many BF drug-response workflows operate on 2D images, projected views or organoid-level summary measurements [3, 6, 11, 26]. Although useful, projection-based analyses can discard volumetric information from the Z-stack and collapse structures that are separated axially into the same XY plane [16]. This is particularly problematic in dense or heterogeneous cultures, where overlapping cells and aggregates can confound both instance separation and estimation of cellular burden. Volumetric analysis is therefore desirable when BF imaging is used to derive longitudinal quantitative readouts.

Reliable 3D instance segmentation is a key step toward this goal. Classical image-analysis strategies commonly combine thresholding, distance transforms and watershed segmentation[17, 27]. Watershed is effective for separating touching structures, but global application to artefact-prone BF foreground can generate spurious seeds and fragmented objects because halo gradients, debris and texture are mistaken for cellular boundaries. Deep-learning and foundation-model-based approaches have substantially improved cellular segmentation, including StarDist, Cellpose, Omnipose, microSAM, CellSAM and Cellpose-SAM (CP-SAM) [1, 5, 15, 18, 22, 24], while methods such as BFS-Net and u-Segment3D have addressed Z-stack or 3D cellular segmentation using weak supervision or 2D-to-3D consensus strategies[7, 29]. However, dense voxel-level 3D annotations remain difficult to obtain for longitudinal BF datasets, and direct application of general-purpose models does not necessarily resolve the errors most relevant to downstream drug-response quantification. For drug-response studies, the utility of an image-analysis workflow should therefore also be evaluated by the biological relevance and consistency of the treatment-response measurements derived from it.

In this study, we investigated whether longitudinal label-free 3D BF imaging could provide biologically meaningful treatment-response measurements across four cancer-model datasets: BR4, A-431, SMU030R and WMD033. We developed a 3D BF image-analysis framework **(Figure 1)** in which Cellpose-SAM (CP-SAM) provides initial volumetric instance proposals, followed by targeted correction of BF-associated artefact-like detections and merged cellular structures. Rather than applying global segmentation refinement, correction is restricted to objects showing evidence of these recurrent failure modes. The resulting 3D masks were used to derive cell-count and foreground-based measurements of treatment response. These measurements were evaluated against independent Airyscan fluorescence and CellTiter-Glo 3D endpoints and compared with conventional and general-purpose image-analysis approaches. We further examined whether foreground-fraction-derived measurements could be followed across repeated imaging timepoints to characterise longitudinal treatment response between conventional endpoint assays. This study therefore evaluates 3D BF image analysis primarily by its ability to generate biologically relevant, non-destructive and time-resolved measurements of drug response in 3D cancer models.

**Figure 1:**
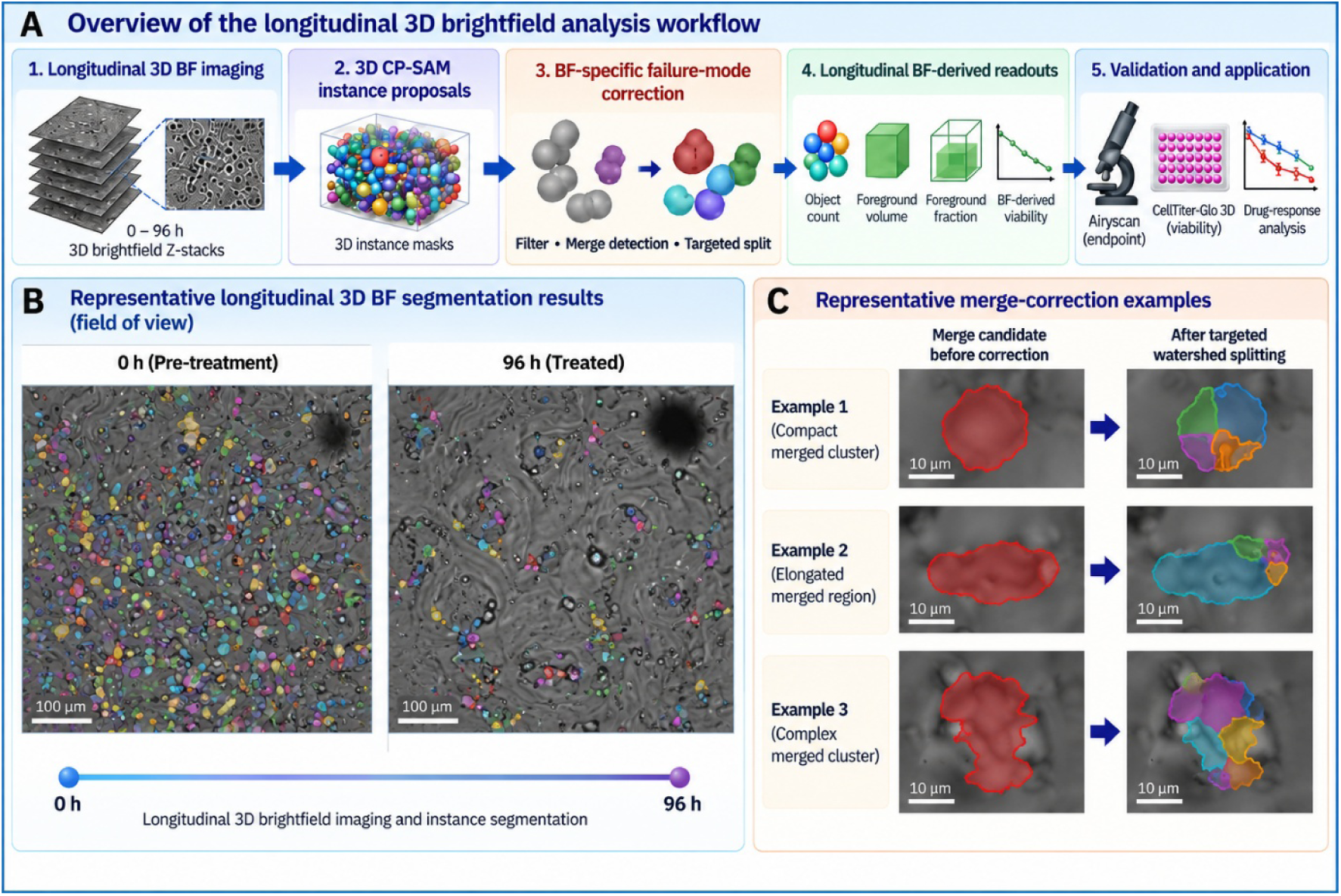
Overview of the proposed label-free 3D brightfield image analysis framework for longitudinal drug-response tracking

## 2 Methods

### 2.1 Cancer models, treatment conditions and endpoint validation

Longitudinal 3D BF Z-stack imaging was evaluated across four cancer model datasets: BR4, SMU030R [2], A-431 and WMD033. The BR4 melanoma cells were bioprinted in Px03.28 matrix (^∽^3,000 cells per plug) and treated after one day of culture with the MEK inhibitor, trametinib (0.5, 1, 2, 4 and 8 nM) or DMSO vehicle control. One tile region was acquired per BR4 model. A-431, an epidermoid carcinoma cell line, was bioprinted in Px01.28 matrix (^∽^3,000 cells per plug) and treated after one day of culture with the chemotherapeutic agent cisplatin (1, 2, 5, 10 and 20 *µ*M) or sodium chloride control. Four tile regions were acquired to encompass each model.

SMU030R and WMD033 are patient-derived melanoma cell lines. SMU030R was established from a progressing lesion following resistance to dabrafenib/trametinib combination treatment, whereas WMD033 was derived from a pre-treatment melanoma biopsy [2]. Both models were bioprinted in Px01.28 matrix (^∽^3,000 cells per plug), cultured for six days and treated with dabrafenib/trametinib at a 10:1 ratio (15.625/1.565, 31.25/3.125, 62.5/6.25, 125/12.5 and 250/25 nM) or DMSO control. Four tile regions were acquired per model.

Independent endpoint measurements were used to evaluate whether BF-derived readouts reflected biological treatment response. CTG 3D provided a biochemical viability reference across all four datasets, with values background-corrected and normalised to the corresponding untreated or vehicle-control condition. Airyscan fluorescence provided an independent imaging-derived endpoint: Hoechst/propidium-iodide-based live-cell counts were used for BR4 and A-431, while Calcein AM fluorescence was used for SMU030R and WMD033. Accordingly, count-derived BF viability was compared with Airyscan live-cell counts for BR4 and A-431, whereas foreground-fraction-derived BF viability was compared with Calcein AM fluorescence for SMU030R and WMD033 and with CTG 3D across all four datasets. Detailed staining, incubation and imaging protocols are provided in Supplementary Methods.

### 2.2 Initial 3D Instance Proposal Generation Using CP-SAM

The proposed framework converts longitudinal label-free 3D BF Z-stacks into segmentation-derived measurements for drug-response tracking. For each treatment condition *d* and imaging timepoint *t*, the input is a 3D BF volume *I_d,t_*. Each Z-stack contains a sequence of axial slices acquired from the same 3D culture at a given imaging timepoint. The goal of the proposed framework is to generate a final labelled 3D instance mask, from which longitudinal BF-derived readouts are extracted and compared with independent endpoint validation measurements. Each Z-stack was first min-max normalised to reduce intensity-scale variation. CP-SAM was then applied directly to the normalised 3D volume to generate an initial labelled instance mask,

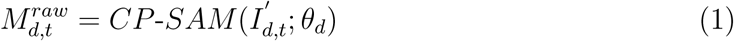

where *θ_d_* denotes the dataset-specific CP-SAM parameters, including expected object diameter and cell-probability threshold. CP-SAM was selected as the initial proposal generator because it provides general-purpose cellular segmentation without requiring dense 3D annotations specific to the present BF datasets. However, direct inspection of the raw proposals revealed two recurrent failure modes that can substantially bias downstream drug-response measurements: small artefact-like detections caused by BF texture, halo effects, debris or weak boundaries, and oversized merged instances in dense or aggregated regions. Raw CP-SAM masks were therefore not used directly for quantitative analysis. Instead, we introduced a BF-specific post-processing strategy that selectively addresses these failure modes while retaining otherwise plausible CP-SAM instances.

### 2.3 BF-specific post-processing

The post-processing framework consists of three sequential components as below. Importantly, watershed is not applied globally to the complete BF foreground. Instead, it is restricted to candidate objects that are unusually large relative to the within-stack object-volume distribution.

#### Biologically constrained volume screening

For each labelled object *i* in the raw CP-SAM mask, object volume was calculated as the number of voxels assigned to that instance. Objects were retained only if their volume, *V_i_*, fell within a biologically plausible range, [MIN_VOL, MAX_VOL]. In addition, very large, connected components were removed if they occupied more than 2% of the total stack volume (*V_stack_*). Hence, an object was retained if

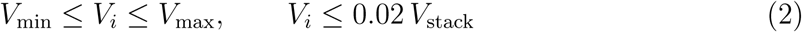

This criterion was intended to suppress segmentation leakage, in which background texture, hydrogel boundaries or densely connected foreground regions are incorrectly assigned to a single object. The resulting filtered mask therefore removes both very small texture- or debris-associated detections and implausibly large, connected regions before merge correction is attempted. This screening step is important for the downstream task because both false small objects and large leakage regions directly distort instance counts and foreground-based measurements.

#### Adaptive merge-candidate detection

Following volume screening, the remaining objects were evaluated for possible merging. A fixed merge threshold was not used because object scale and density varied substantially between cell models, doses and imaging timepoints. Instead, merge detection was adapted independently to the object-volume distribution of each Z-stack. For each filtered stack, the 95th percentile of accepted object volumes (*P*_95_) was calculated. The merge threshold and candidate criterion were defined as

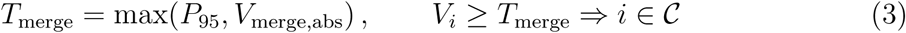

where *V*_merge,abs_ is the dataset-specific minimum absolute merge volume and *C* is the set of candidate merged instances. The percentile term allows candidate selection to adapt to changes in morphology and cellular burden within individual stacks. The absolute lower bound prevents the adaptive threshold from becoming unrealistically small in sparse or strongly treated conditions, where the overall volume distribution may shift towards smaller objects. This combination therefore restricts correction to unusually large upper-tail objects without automatically treating every large cell or cluster as a segmentation error.

#### Targeted local watershed splitting

Only objects identified as merge candidates were subjected to watershed-based correction. For each candidate, a local bounding-box crop was extracted and the 3D Euclidean distance transform was computed within the binary candidate mask. Local maxima were used as candidate internal markers representing potential centres of touching objects. Seed detection employed an XY-dominant neighbourhood with limited axial support, reducing the likelihood of generating multiple artificial centres along the Z-axis from elongated or noisy BF structures. Watershed correction was attempted only when the number of detected seeds satisfied 2 *≤ K ≤* 20. The lower bound ensures that a candidate contains evidence for at least two internal centres before splitting is attempted. The upper bound acts as a conservative safeguard against artefact-driven over-segmentation because very large or irregular BF regions can generate numerous local maxima from halo edges, debris or textured foreground. For candidates satisfying the seed criterion, marker-controlled watershed was applied to the negative distance transform within the candidate region:

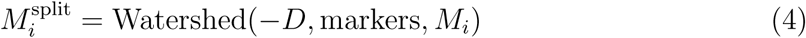

The resulting sub-objects were accepted only when they satisfied the same volume constraints used during the initial screening stage. If the marker criterion failed, or if the resulting sub-objects did not satisfy the post-split volume constraints, the original candidate was retained unchanged. The final instance mask therefore consists of unchanged filtered objects together with only those split sub-objects that passed both marker and volume validation. This selective strategy differs from conventional global watershed segmentation by restricting splitting to objects with explicit evidence of merging, thereby reducing unnecessary fragmentation of correctly segmented BF structures.

### 2.4 Longitudinal BF-derived quantitative readouts

Three primary measurements were extracted from each final labelled 3D instance mask: instance count, total foreground volume and foreground fraction. These were defined as

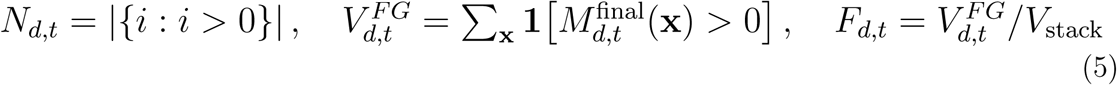

Here, *N_d,t_* represents the number of unique non-background labels, *V_d,t_^F^^G^* the number of voxels assigned to any segmented object, and *F_d,t_* the fraction of the Z-stack occupied by segmented foreground. These measurements capture complementary aspects of treatment response. Instance count reflects changes in the number of segmented objects, whereas foreground volume and foreground fraction describe overall cellular burden and can therefore reflect changes in both object number and size.

#### BF-derived viability-related response

To facilitate comparison across treatment conditions and timepoints, each BF-derived metric was normalised to the corresponding untreated or vehicle-control condition at the same imaging timepoint. For a generic BF metric *X*,

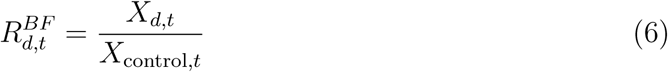

Count-derived BF viability was used when the independent biological reference was based on cell number, specifically Airyscan live-cell counts for BR4 and A-431. Foreground-fraction-derived BF viability was used when the independent reference reflected whole-field viable burden or fluorescence signal, including CTG 3D and Calcein AM measurements. Because the BF-derived response can be calculated at every imaging timepoint, the same formulation provides a longitudinal viability-related trajectory throughout treatment rather than only a terminal endpoint measurement. Importantly, this measure is interpreted as a BF-derived viability-related index, rather than a direct biochemical measurement of viability.

The same processing logic was retained across BR4, A-431, SMU030R and WMD033, with adaptation limited to six interpretable parameters: CP-SAM diameter, cell-probability threshold, minimum and maximum object volume, minimum absolute merge volume and split distance. Across datasets, diameter ranged from 60-100, cell probability from 0.15-0.90, minimum object volume from 500-1,000 voxels, maximum object volume from 50,000-80,000 voxels, MERGE_ABS_VOL from 20,000-30,000 voxels, and split distance from 8-10. Parameters were selected from representative control, low- and high-dose conditions spanning early and late timepoints, using object scale, detection quality and object-volume distributions to guide adaptation. Full dataset-specific settings are provided in **Supplementary Table S1**. Taken together, the framework converts longitudinal 3D BF image stacks into biologically interpretable, time-resolved treatment-response measurements while retaining volumetric information throughout the analysis. By combining selective correction of BF-specific segmentation errors with control-normalised image-derived readouts, the same workflow can be applied across imaging timepoints and compared with independent endpoint measurements. This same image-derived metric can be used to describe intermediate treatment-response trends at timepoints for which destructive endpoint measurements are unavailable. In this way, the framework provides a label-free approach for longitudinal viability-related analysis and treatment-response trajectory characterisation in 3D cancer models.

## 3 Results

The proposed framework was evaluated according to its ability to generate biologically meaningful drug-response readouts from longitudinal 3D BF imaging. Because dense voxel-level ground-truth annotations were unavailable, evaluation focused mainly on agreement with independent biological endpoint measurements.

### 3.1 Comparison with Conventional and General-Purpose Segmentation Baselines

To assess the downstream biological utility of the proposed framework, we compared it with two conventional BF analysis strategies–2D focus-stack segmentation and global 3D watershed and four general-purpose or microscopy-oriented segmentation methods: StarDist, Omnipose, microSAM and CellSAM. Because these approaches operate on different image representations, the comparison focused on the consistency of segmentation-derived biological readouts rather than voxel-level segmentation accuracy.

The conventional baselines illustrated two important limitations. Collapsing a BF Z-stack into a single extended-depth-of-focus image removes axial information and can combine structures that overlap in XY but are separated along the Z-axis. In contrast, the proposed framework operates directly on the full 3D volume and preserves depth-resolved information for volumetric instance and foreground-based measurements (Supplementary Figure S1). Global 3D watershed showed a different failure mode, producing extensive fragmentation and inflated object counts in representative BR4 conditions, particularly in the treated 96 h sample despite reduced cellular burden (Supplementary Figure S2). This behaviour is consistent with the sensitivity of global threshold- and watershed-based segmentation to BF halo edges, intensity texture, shadows and fragmented foreground, motivating the use of watershed only for adaptively selected merge candidates.

Quantitative comparison at the 96 h endpoint further showed substantial variation across datasets and endpoint modalities (Table 1). Global 3D watershed produced weak or negative associations in several comparisons, whereas the 2D focus-stack baseline performed poorly for Airyscan count-based validation in BR4 and A-431 but retained stronger agreement with CTG 3D and melanoma fluorescence endpoints. This suggests that projected foreground area can preserve gross cellular burden in some settings even when instance-level information is unreliable.

**Table 1:**
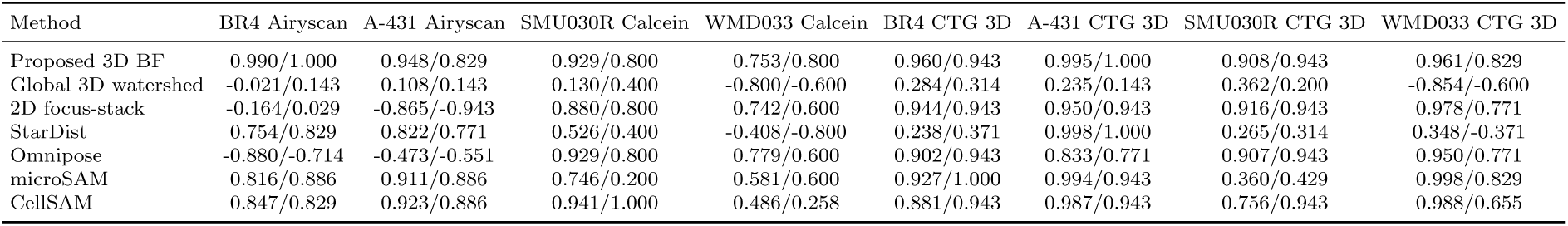
Cross-dataset downstream biological agreement of the proposed framework and segmentation baselines at the 96 h endpoint. Values are Pearson *r*/Spearman *ρ*.

| Method | BR4 Airyscan | A-431 Airyscan | SMU030R Calcein | WMD033 Calcein | BR4 CTG 3D | A-431 CTG 3D | SMU030R CTG 3D | WMD033 CTG 3D |
|---|---|---|---|---|---|---|---|---|
| Proposed 3D BF | 0.990/1.000 | 0.948/0.829 | 0.929/0.800 | 0.753/0.800 | 0.960/0.943 | 0.995/1.000 | 0.908/0.943 | 0.961/0.829 |
| Global 3D watershed | -0.021/0.143 | 0.108/0.143 | 0.130/0.400 | -0.800/-0.600 | 0.284/0.314 | 0.235/0.143 | 0.362/0.200 | -0.854/-0.600 |
| 2D focus-stack | -0.164/0.029 | -0.865/-0.943 | 0.880/0.800 | 0.742/0.600 | 0.944/0.943 | 0.950/0.943 | 0.916/0.943 | 0.978/0.771 |
| StarDist | 0.754/0.829 | 0.822/0.771 | 0.526/0.400 | -0.408/-0.800 | 0.238/0.371 | 0.998/1.000 | 0.265/0.314 | 0.348/-0.371 |
| Omnipose | -0.880/-0.714 | -0.473/-0.551 | 0.929/0.800 | 0.779/0.600 | 0.902/0.943 | 0.833/0.771 | 0.907/0.943 | 0.950/0.771 |
| microSAM | 0.816/0.886 | 0.911/0.886 | 0.746/0.200 | 0.581/0.600 | 0.927/1.000 | 0.994/0.943 | 0.360/0.429 | 0.998/0.829 |
| CellSAM | 0.847/0.829 | 0.923/0.886 | 0.941/1.000 | 0.486/0.258 | 0.881/0.943 | 0.987/0.943 | 0.756/0.943 | 0.988/0.655 |

General-purpose methods also showed marked dataset dependence. StarDist, Omnipose, microSAM and CellSAM each achieved strong agreement for selected dataset-endpoint combinations but showed substantial reductions or negative associations in others. The proposed framework was not numerically superior in every individual comparison; rather, its main advantage was consistent positive biological agreement across all four datasets and both endpoint modalities, with fluorescence Pearson correlations of *r* = 0.753-0.990 and CTG 3D correlations of *r* = 0.908-0.995. These findings indicate that strong performance on an individual dataset does not necessarily translate into robust downstream quantification across heterogeneous cancer models.

### 3.2 Targeted Merge Correction is Conservative and Transferable Across Datasets

Across the four datasets, 1,210-3,037 merge candidates were detected, with at least one candidate present in 47/54 to 54/54 stacks. Only a subset was accepted for splitting: 314-723 split events per dataset, corresponding to global split rates of 18.39-25.95%. A-431 showed the lowest split rate (18.39%), whereas BR4 showed the highest (25.95%); thus, approximately three-quarters of detected candidates were retained unchanged. Accepted splits occurred in 45/54 to 54/54 stacks and generated 856-1,966 additional valid instances across datasets. These results show that candidate detection did not automatically trigger correction; splitting occurred only when internal distance-transform markers and post-split volume constraints supported plausible separation. The same conservative merge-correction logic therefore transferred across datasets with different morphologies and cellular densities without indiscriminately increasing instance counts. Full dataset-level statistics are provided in **Supplementary Table S2**. Dose-level analysis at 96 h further showed that merge correction was generally more frequent in untreated or lower-dose conditions, while candidate detection did not necessarily result in accepted splitting, further supporting the conservative behaviour of the correction strategy (**Supplementary Figure S3**). Such conservative behaviour is important for longitudinal drug-response analysis because excessive splitting can inflate cell-count trends, whereas unresolved merges can underestimate cellular burden in dense regions.

### 3.3 Cross-Dataset Endpoint Validation Against Airyscan and CellTiter-Glo 3D

To determine whether the segmentation-derived BF readouts reflected biological treatment response, the proposed framework was evaluated against independent fluorescence-based and biochemical endpoint measurements across all four datasets. For BR4 and A-431, count-derived BF viability was compared with Airyscan-derived live-cell counts, whereas foreground-fraction-derived BF viability was compared with Calcein AM fluorescence for SMU030R and WMD033. Foreground-fraction-derived BF viability was additionally compared with CTG 3D across all four datasets.

The proposed framework showed consistently positive agreement with fluorescence-based endpoints, with Pearson correlations ranging from 0.753 to 0.990 (Table 2). BR4 showed the strongest agreement with Airyscan live-cell count (*r* = 0.990, *ρ* = 1.000), followed by A-431 (*r* = 0.948, *ρ* = 0.829). SMU030R showed strong agreement with Calcein AM fluorescence (*r* = 0.929, *ρ* = 0.800), while WMD033 showed a lower but still positive Pearson correlation (*r* = 0.753) with preserved rank-order agreement (*ρ* = 0.800). Fluorescence measurements for SMU030R and WMD033 were available for four treatment conditions and were therefore interpreted as fluorescence-signal rather than direct cell-count validation.

**Table 2:** Cross-dataset validation of BF-derived readouts against fluorescence and CTG 3D endpoints. Higher correlation and lower error indicate better agreement.

| Dataset | Fluorescence endpoint | Fluor. *r* ↑ | Fluor. *ρ* ↑ | nMAE ↓ | nRMSE ↓ | CTG *r* ↑ | CTG *ρ* ↑ | MAE ↓ | RMSE ↓ |
|---|---|---|---|---|---|---|---|---|---|
| BR4 | Airyscan live-cell count | 0.990 | 1.000 | 0.130 | 0.173 | 0.960 | 0.943 | 11.82 | 15.78 |
| A-431 | Airyscan live-cell count | 0.948 | 0.829 | 0.253 | 0.325 | 0.995 | 1.000 | 4.37 | 5.56 |
| SMU030R | Calcein AM signal | 0.929 | 0.800 | 0.090 | 0.116 | 0.908 | 0.943 | 24.45 | 27.36 |
| WMD033 | Calcein AM signal | 0.753 | 0.800 | 0.314 | 0.340 | 0.961 | 0.829 | 14.00 | 17.02 |

*Note:* Fluorescence columns report comparison with Airyscan live-cell count for BR4 and A-431 (*n* = 6) and Calcein AM fluorescence for SMU030R and WMD033 (*n* = 4). CTG 3D comparisons used all six conditions (*n* = 6). Fluorescence errors are normalized MAE and RMSE; CTG MAE and RMSE are reported in percentage points.

Foreground-fraction-derived BF viability also showed strong agreement with CTG 3D across all datasets, with Pearson correlations ranging from 0.908 to 0.995. A-431 showed the strongest CTG agreement (*r* = 0.995, *ρ* = 1.000), while BR4 and WMD033 showed similarly high correlations (*r* = 0.960 and 0.961, respectively). SMU030R showed the lowest Pearson correlation (*r* = 0.908) but retained strong rank-order agreement (*ρ* = 0.943). Overall, these results show that BF-derived measurements captured biologically relevant treatment-response trends across heterogeneous cancer models and endpoint modalities. Count-derived BF viability agreed with count-based fluorescence measurements where available, while foreground-fraction-derived BF viability showed consistently strong agreement with CTG 3D, supporting its subsequent use for longitudinal treatment-response tracking.

### 3.4 Treatment Response Tracking with Longitudinal Foreground-Fraction-Derived BF Viability

After establishing conservative segmentation behaviour and endpoint agreement, we evaluated whether the corrected 3D masks could support longitudinal treatment-response tracking. For each dose and imaging timepoint, foreground fraction was calculated from the final 3D instance mask and normalised to the corresponding untreated or vehicle-control condition at the same timepoint. This generated a foreground-fraction-derived BF viability index that could be followed throughout the imaging period.

Across all four datasets, the BF-derived trajectories showed treatment-associated changes over time (Figure 2). In BR4 and A-431, higher treatment doses produced progressively lower BF-derived viability toward 96 h. Similar dose-dependent reductions were observed in SMU030R and WMD033, although the magnitude and temporal pattern differed between datasets. These trajectories demonstrate that the segmentation-derived readout can capture longitudinal changes in cellular burden across treatment conditions rather than providing only a terminal measurement. Unlike CTG 3D, which is available only at selected destructive endpoint measurements, the BF-derived index can be calculated at every imaging timepoint using the same label-free imaging workflow. It therefore provides intermediate treatment-response information between endpoint assays and enables longitudinal characterisation of response dynamics in 3D cancer models.

**Figure 2:**
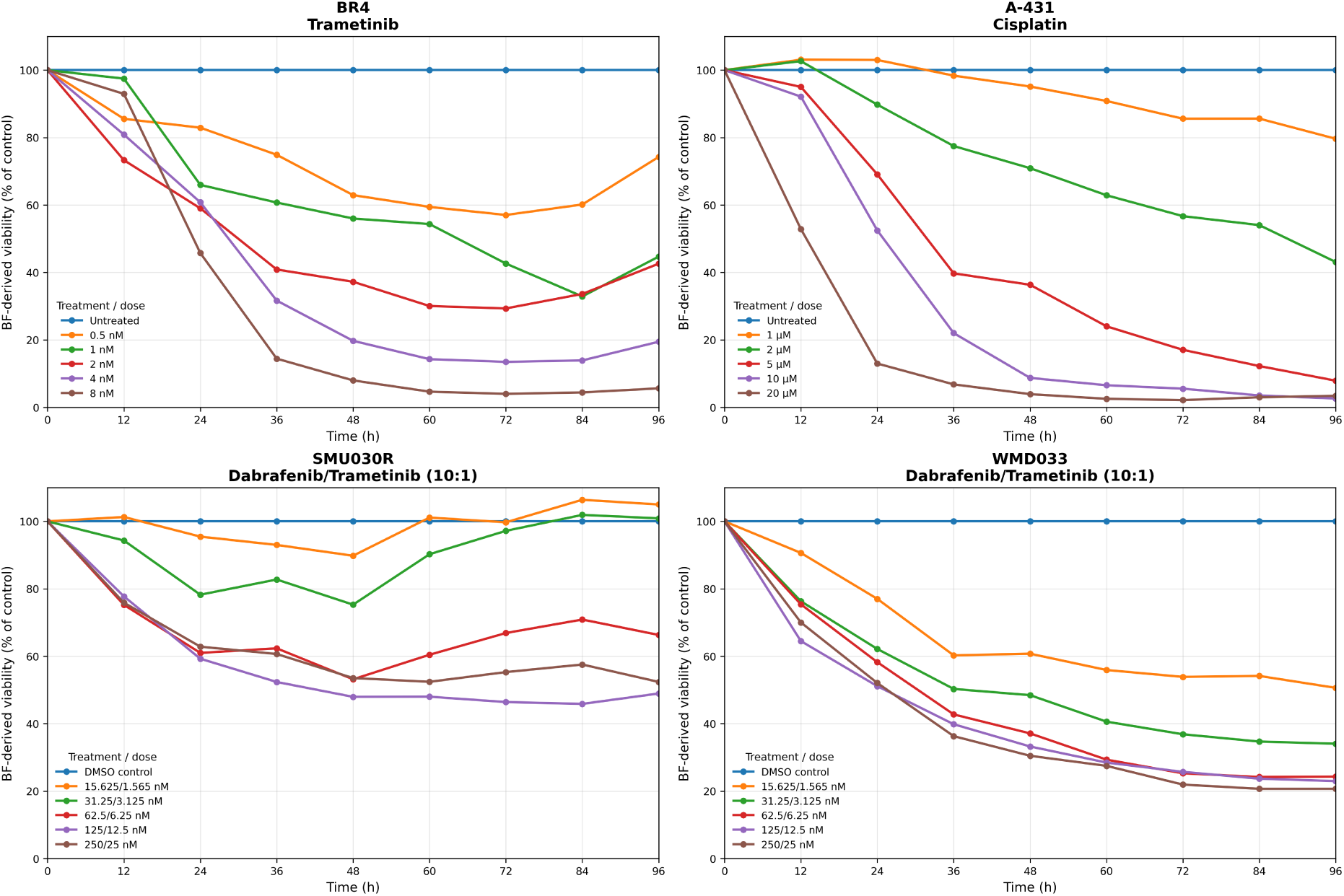
Longitudinal foreground-fraction-derived BF viability across four 3D cancer model datasets: BR4, A-431, SMU030R and WMD033.

Importantly, foreground-fraction-derived BF viability should be interpreted as an image-derived viability-related index rather than a direct biochemical measure of viability. Foreground fraction reflects segmented cellular burden and is influenced by both object number and object size. Its biological relevance is supported by the endpoint comparisons in Section 3.3, while its principal advantage is the ability to provide time-resolved response trajectories from repeated label-free BF imaging.

## 4 Discussion

This study addressed a practical limitation of longitudinal 3D brightfield imaging: how to convert artefact-prone Z-stacks into quantitative treatment-response readouts that remain biologically interpretable across heterogeneous cancer models. The framework was therefore designed around the downstream task rather than segmentation accuracy alone. CP-SAM provided general-purpose 3D instance proposals, while BF-specific post-processing targeted two error modes that directly affect quantitative drug-response analysis-small artefact-like detections and merged objects in dense regions. The results support an application-focused view of segmentation in which the value of the computational pipeline is determined by the reliability of the biological measurements derived from it.

A central feature of the framework is that correction is selective rather than global.

Volume screening suppresses implausible detections, while watershed splitting is applied only to unusually large candidates and retained only when internal marker structure and post-split volume criteria support plausible separation. Across all four datasets, approximately three-quarters of detected merge candidates were left unchanged, indicating that candidate detection did not automatically translate into additional instances. This behaviour is important in longitudinal BF imaging because indiscriminate splitting can inflate count-derived response trends, whereas unresolved merging can underestimate cellular burden. The same processing logic was applicable across BR4, A-431, SMU030R and WMD033, with adaptation limited to a small number of interpretable parameters. These findings demonstrate portability across the four evaluated datasets, while broader generalisability remains to be established in additional biological and imaging settings.

The benchmark results further highlight why downstream biological evaluation is important. Conventional and general-purpose segmentation approaches performed strongly for selected dataset-endpoint combinations, but their performance varied substantially across models and endpoint modalities. The proposed framework was not numerically superior in every individual comparison; rather, it maintained positive biological agreement across all evaluated datasets and endpoint types while preserving volumetric information. This distinction is particularly relevant when dense voxel-level ground truth is unavailable: a segmentation method may appear plausible or perform well in one setting yet still produce unstable biological measurements after transfer to another dataset. For longitudinal drug-response applications, consistency of the derived quantitative readout is therefore an important complement to conventional segmentation-centric evaluation.

The biological utility of the framework is most apparent in the longitudinal foreground-fraction-derived response trajectories. Independent fluorescence and CTG 3D measurements supported the biological relevance of the BF-derived readouts at endpoint, while the same image-derived metric could then be calculated at intermediate imaging timepoints. This provides temporal information that destructive endpoint assays cannot supply from the same workflow. The trajectories also differed between datasets, indicating that longitudinal BF analysis can capture model-specific response dynamics rather than simply reproducing a single terminal ranking. Such information may be useful for distinguishing response patterns such as early growth suppression, delayed loss of cellular burden, partial recovery or emerging resistance, although these biological interpretations will require direct validation in future experiments.

Foreground fraction should nevertheless be interpreted as a BF-derived viability-related index rather than a biochemical measure of viability. CTG 3D reflects ATP-dependent metabolic activity, whereas BF foreground fraction quantifies segmented cellular structure within the imaged volume. It can therefore be influenced by cell number, cell size, morphology, aggregation, swelling, fragmentation and residual damaged structures. The observed correlations indicate that the two measurements capture related treatment-response trends, but the variation in absolute error across datasets also shows that they are not numerically interchangeable. The value of the BF-derived index is therefore its ability to provide repeated, non-destructive measurements of relative structural response over time, rather than to reproduce CTG 3D exactly.

The ability to derive longitudinal treatment-response measurements from label-free 3D imaging may ultimately be relevant to functional precision oncology, particularly where repeated measurements from *ex vivo* models are desirable. However, the present study does not establish clinical decision-making capability. The current findings support the framework as a computational research tool for longitudinal analysis of 3D cancer models. Translation toward patient-specific applications will require broader validation across patient-derived models, tumour types, treatment classes, extracellular matrices and imaging platforms, together with prospective biological replication and clinically relevant outcome measures.

### Limitations and future directions

Several limitations should be considered. Although the four cancer-model datasets differed in cell type, treatment and morphology, broader validation across tumour models, extracellular matrices, imaging systems and treatment-induced phenotypes is needed before generalising beyond the present setting. BF imaging and destructive endpoint measurements were not necessarily obtained from the same physical culture, and endpoint comparisons involved only *n* = 4 or *n* = 6 treatment conditions with limited independent biological replication. The reported correlations should therefore be interpreted as treatment-condition-level concordance demonstrating technical feasibility rather than exact specimen-level agreement, statistical equivalence or full biological reproducibility. Future studies should use matched or replicated cultures with repeated BF and endpoint measurements to quantify between-experiment variability and repeatability.

Overall, this study developed a label-free 3D brightfield image-analysis framework for longitudinal drug-response tracking in cancer models. The framework combines CP-SAM-based 3D instance proposals with BF-specific post-processing designed to address two recurrent segmentation failure modes: small artefact-like detections and merged instances in dense regions. By integrating biologically constrained volume filtering, adaptive merge-candidate detection, and targeted local watershed splitting, the framework generated interpretable 3D segmentation-derived readouts while preserving volumetric information across longitudinal imaging. Across four cancer model datasets, the resulting BF-derived readouts showed consistent agreement with Airyscan fluorescence and CTG 3D measurements, while comparisons with conventional and general-purpose segmentation baselines highlighted the value of BF-specific processing for downstream biological quantification. Importantly, foreground-fraction-derived BF viability could be calculated at every imaging timepoint, enabling treatment-response trajectories to be followed between endpoint measurements. Overall, the framework provides a practical approach for converting longitudinal 3D BF imaging into biologically meaningful, label-free drug-response readouts and establishes a foundation for broader validation and future morphology- and trajectory-based response analysis.

## Acknowledgements

The authors have no additional acknowledgements to declare.

## Authors’ contributions

H.R. and S.L. contributed to Conceptulasation; S.C.S, A.A., P.R., X.L., S.L. and H.R. contributed to Methodology; A.A. and H.R. contributed to Data Curation; S.C.S and A.A. contributed to Computational Analysis and Validation; S.C.S contributed to Writing - original draft; S.C.S, A.A., P.R., X.L., H.R. and S.L. contributed to Writing - review and editing; P.R., S.L and H.R. contributed to Supervision; H.R. and S.L. contributed to Funding Acquisition.

## Ethics approval and consent to participate

This study was conducted under the project “Treatment response and resistance in cancer models”, reviewed and approved by the Macquarie University Human Research Ethics Committee (HREC 520261984269160), including an approved amendment.

## Consent for publication

Not applicable.

## Data availability

Source code implementing the image-analysis framework is publicly available at https://github.com/SilpaCSCHI/3D-BF-Framework and archived on Zenodo at https://doi.org/10.5281/zenodo.22869313. Experimental imaging and endpoint data are available subject to applicable institutional and data-sharing requirements.

## Additional Information

This paper contains supplementry information

