## Supplementary pdf for "Label-free 3D brightfield image analysis framework for longitudinal drug-response tracking in cancer models"

[*]Corresponding author: silpa.chandrabhasisindhu@hdr.mq.edu.au
[†]Silpa Chandrabhasi Sindhu and Angelo Audish contributed equally to this work.
[‡]Helen Rizos and Sidong Liu are co-senior authors.


**Supplementary file summary:** This PDF contains supplementary endpoint-validation methods, dataset-specific image-analysis parameters, baseline implementations, algorithm details, merge-correction analyses, Supplementary Tables S1–S2 and Supplementary Figures S1–S3.

#### 1 Supplementary Methods

#### S1. Endpoint validation protocols

**CellTiter-Glo 3D assay.** CTG 3D reagent was added to each well at an equal volume to the culture medium, followed by shaking at 700 rpm for 5 min and a further 25 min incubation at room temperature. Luminescence was measured using a CLARIOstar Plus microplate reader. Background signal from cell-free control wells was subtracted, and values were normalised to the corresponding untreated or vehicle-control condition.

**BR4 and A-431 fluorescence endpoint.** Samples were stained with Hoechst 33342 (10 $\mu$g/mL) and propidium iodide (2 $\mu$g/mL), washed, fixed with 4% paraformaldehyde and stored in PBS before imaging. Airyscan imaging was performed using the Zeiss CD7 with LSM 900 and Airyscan 2 functionality. Hoechst-positive nuclei were segmented in Arivis Vision4D using the integrated Cellpose-based workflow, and propidium iodide signal was used to identify compromised or dying cells. Live-cell counts were used as the fluorescence endpoint.

**SMU030R and WMD033 fluorescence endpoint.** Samples were stained using Calcein AM (4 $\mu$M) and Ethidium Homodimer-1 (2 $\mu$M) and incubated at $37^\circ$C in the dark for 40 min. After washing with PBS, Airyscan images were acquired and analysed in Arivis Vision4D. Calcein AM fluorescence was used as the viability-related endpoint.

### S2. Algorithm 1. BF-specific 3D segmentation and longitudinal readout extraction

1. Normalise the 3D brightfield Z-stack $I(d,t)$ to $[0, 1]$.

2. Run CP-SAM on the normalised 3D stack using dataset-specific diameter and cell-probability parameters.

3. For each object, compute object volume and retain it only if $\text{MIN\_VOL} \leq V(o) \leq \text{MAX\_VOL}$ and $V(o) \leq 0.02V_{\text{stack}}$.

4. Compute the 95th percentile of accepted object volumes and define $T_{\text{merge}} = \max(\text{MERGE\_ABS\_VOL}, P_{95})$.

5. Identify likely merged objects with $V(o) \geq T_{\text{merge}}$.

6. For each candidate, crop its bounding box, compute the 3D Euclidean distance transform, and detect local-maxima seeds using an XY-dominant neighbourhood with limited axial support. If $2 \leq K \leq 20$, apply marker-controlled watershed on the negative distance transform. Retain split sub-objects only if they satisfy the same volume gates; otherwise keep the candidate unchanged.

7. Combine unchanged filtered objects and accepted split sub-objects into the final labelled 3D instance mask.

8. From the final mask, compute instance count, total foreground volume and foreground fraction.

9. For a selected BF-derived metric $X$, calculate $R^{BF}_{d,t} = X_{d,t}/X_{\text{control},t}$.

### S3. Dataset-specific parameter adaptation

CP-SAM diameter was selected according to the apparent object scale, while the cell-probability threshold was adjusted to balance missed objects against BF texture- and halo-associated detections. Volume thresholds were selected from object-volume distributions together with visual inspection of representative masks. `MERGE_ABS_VOL` provided the lower bound for adaptive merge detection, while split distance controlled the spacing of internal watershed markers. The framework was initially developed using BR4 and subsequently applied to A-431, SMU030R and WMD033 by adapting only these six parameters.

### S4. Conventional baseline implementations

**2D focus-stack segmentation baseline.** Each BF Z-stack was collapsed into a single 2D image using the extended depth-of-focus wavelet method in ZEN Blue. The resulting images were divided into patches for processing. Preprocessing included min–max intensity normalisation, Gaussian denoising and grayscale inversion. Normalised and inverted versions of each

Table S1: Dataset-specific parameter settings used in the proposed BF-specific segmentation framework.

| Configuration | Diameter | Cellprob | MIN_VOL | MAX_VOL | MERGE_ABS_VOL | Split distance |
| --- | ---: | ---: | ---: | ---: | ---: | ---: |
| BR4 | 60 | 0.20 | 500 | 50,000 | 20,000 | 8 |
| A-431 | 100 | 0.90 | 1,000 | 80,000 | 20,000 | 10 |
| SMU030R | 80 | 0.35 | 900 | 80,000 | 30,000 | 10 |
| WMD033 | 70 | 0.15 | 500 | 70,000 | 22,000 | 8 |

patch were segmented independently using pretrained Cellpose and microSAM models. The resulting masks were fused, stitched according to their original spatial coordinates and relabelled to generate a full-field 2D instance mask. Because this baseline operates on a projected representation, it cannot retain axial information or distinguish structures that overlap in XY but are separated along the Z-axis. It was therefore included as a projection-based baseline rather than as a directly matched 2D equivalent of the proposed 3D framework.

**Conventional global 3D watershed baseline.** BF TIFF slices were stacked into a 3D volume, converted to grayscale and min–max normalised to $[0, 1]$. Per-slice background correction using Gaussian smoothing was followed by intensity inversion to enhance dark BF cellular structures relative to the background. A foreground mask was generated using a scaled Otsu threshold, followed by removal of small components and 3D morphological closing. Marker seeds were derived from local maxima of the 3D Euclidean distance transform using an XY-dominant footprint to stabilise peak detection across depth. Marker-controlled 3D watershed was then applied, followed by object-volume filtering and relabelling with consecutive instance IDs for downstream comparison.

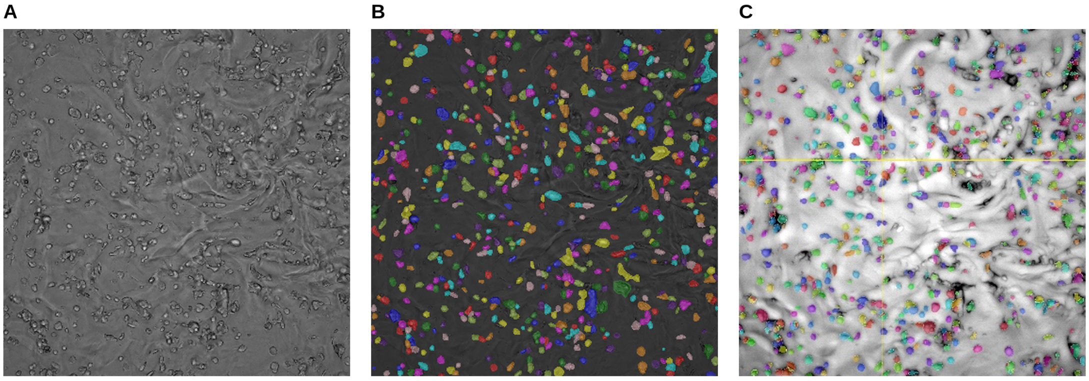


Figure S1: Comparison of 2D focus-stacked and 3D volumetric segmentation of the same brightfield Z-stack. **(A)** Representative brightfield image from the 3D Z-stack. **(B)** Corresponding segmentation obtained using the 2D focus-stack pipeline after extended-depth-of-focus projection. **(C)** Segmentation obtained directly from the full 3D BF Z-stack using the proposed framework. The comparison illustrates the loss of axial information associated with projection-based analysis and the preservation of volumetric information by the proposed 3D approach.

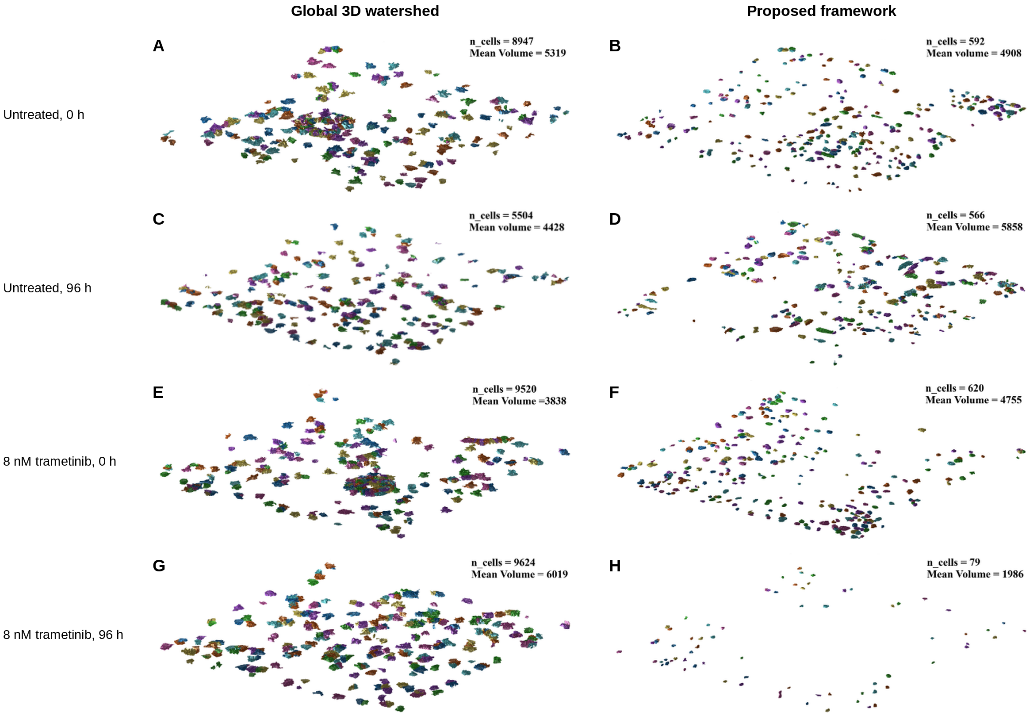


Figure S2: Comparison of the proposed 3D BF segmentation framework with a conventional global 3D watershed baseline in the BR4 melanoma model. Representative 3D isosurface renderings are shown for untreated and 8 nM trametinib-treated conditions at 0 h and 96 h. **(A,B)** Untreated, 0 h; **(C,D)** untreated, 96 h; **(E,F)** 8 nM trametinib, 0 h; and **(G,H)** 8 nM trametinib, 96 h. Within each pair, the left panel **(A,C,E,G)** shows the conventional global 3D watershed output and the right panel **(B,D,F,H)** shows the proposed framework output. Global watershed produced extensive fragmentation and inflated object counts, particularly in the treated 96 h condition, whereas the proposed framework preserved the expected reduction in segmented cellular burden.

### 2 Supplementary Results

#### Merge-correction summary across datasets

Table S2: Merge-correction summary across datasets.

| Dataset | Merge candidates | Stacks with $\geq 1$ candidate | Split events | Stacks with $\geq 1$ split | Global split rate | Added instances |
| --- | ---: | ---: | ---: | ---: | ---: | ---: |
| BR4 | 1,210 | 47/54 | 314 | 45/54 | 25.95% | 856 |
| SMU030R | 3,037 | 54/54 | 723 | 54/54 | 23.81% | 1,966 |
| A-431 | 2,713 | 54/54 | 499 | 46/54 | 18.39% | 1,434 |
| WMD033 | 2,646 | 54/54 | 609 | 54/54 | 23.02% | 1,715 |

#### Dose-level merge-correction behaviour at the 96 h endpoint

To further examine how merge correction varied across treatment conditions, the number of merge candidates, accepted split events and added instances was evaluated at 96 h for each dataset and dose condition. For SMU030R and WMD033, Dose 1–5 correspond to dabrafenib/trametinib concentrations of 15.625/1.565, 31.25/3.125, 62.5/6.25, 125/12.5 and 250/25 nM, respectively. Bar charts show the number of merge candidates, accepted split events, and added instances at 96 h for each dose or condition in BR4, A-431, SMU030R, and WMD033. Merge candidates are filtered objects exceeding the adaptive merge threshold; split events are candidates for which local watershed splitting was accepted; added instances represent the net increase in instance count resulting from accepted splits. Merge correction was generally more frequent in untreated or low-dose conditions. In BR4, the untreated condition contained 38 merge candidates and 8 accepted split events, whereas the highest-dose 8 nM trametinib condition contained no merge candidates or accepted splits. A similar pattern was observed in SMU030R and WMD033, where control and lower-dose conditions generally contained more merge candidates and accepted splits than higher-dose conditions. A-431 showed a different pattern. Although several merge candidates were detected in untreated and low-dose conditions, only a small proportion were accepted for splitting. For example, the untreated A-431 condition contained 47 merge candidates but no accepted split events. This indicates that detection of a large candidate object did not automatically trigger watershed correction; splitting was accepted only when the internal seed structure and post-split validation criteria supported plausible separation. Overall, the dose-level analysis further supports the conservative behaviour of the merge-correction module across treatment conditions.

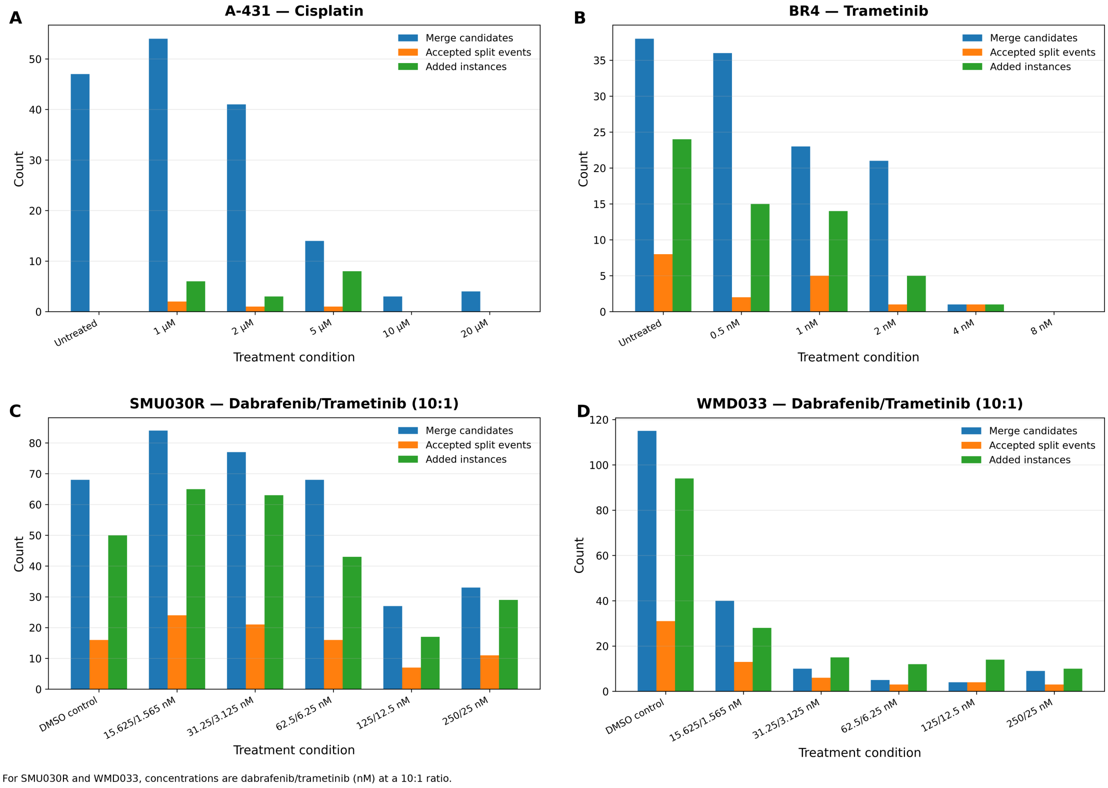



Figure S3: Dose-level merge-correction behaviour at the 96 h endpoint across four datasets. Bars show the number of merge candidates, accepted split events and added instances for each treatment condition. BR4 was treated with trametinib, A-431 with cisplatin, and SMU030R and WMD033 with dabrafenib/trametinib combinations at a 10:1 ratio. For SMU030R and WMD033, concentrations are reported as dabrafenib/trametinib in nM
